# Circulating tissue-derived proteomes provide molecular readouts of organ status across species

**DOI:** 10.64898/2026.11.30.769655

**Authors:** Christofer Karlsson, Erik Malmström, Tirthankar Mohanty, Alejandro Gomez Toledo, Aaron Scott, Eleni Bratanis, Yashuan Chao, Anahita Bakochi, Patrik Önnerfjord, Natália Pinto de Almeida, Jared Deyarmin, Joanna Kirkpatrick, Stephanie N. Samra, Jeffrey D. Esko, Lars Malmström, Florea Lupu, Alex F de Vos, Tom van der Poll, Lisa Mellhammar, Fredrik Kahn, Adam Linder, Oonagh Shannon, Johan Malmström

## Abstract

Blood plasma provides a minimally invasive window into organ physiology through proteins released from tissues. However, whether tissue-derived plasma proteins quantitatively reflect organ status during disease and are conserved across species remains unknown. Here, we integrated 1,578 proteome maps from six murine sepsis models, an *Escherichia coli* baboon model, and a human sepsis cohort. In mice, organ-specific proteome remodeling was accompanied by increased levels of tissue-derived proteins in plasma. These signatures reflected bacterial burden, histopathology, disease severity, and established markers of organ dysfunction, and were conserved across mice, baboons, and humans despite biological and clinical heterogeneity. In patients with suspected sepsis, these signatures stratified clinically distinct subgroups with increasing organ failure, intensive care utilization, vasopressor requirement, and mortality. Together, these findings establish tissue-derived plasma proteins as quantitative molecular reporters of organ status and position plasma proteome as a systems-level readout for monitoring multiple organs across species.

## Introduction

The plasma proteome is continuously shaped by the bidirectional exchange of proteins between the circulation and tissues. While the liver produces most of the abundant plasma proteins responsible for transport, maintenance of colloid osmotic pressure, and regulation of complement and coagulation, the circulation also contains thousands of proteins originating from diverse organs and cell types^1^. The abundance of these circulating tissue-derived proteins can reflect biological processes occurring within their tissues of origin, raising the possibility that the circulating proteome provides a minimally invasive readout of organ physiology.

Realizing this potential has, however, been limited by the difficulty of assigning circulating proteins to their tissue and cellular sources. Recent tissue-resolved protein atlases have addressed this challenge by linking circulating proteins to specific tissues and cell types, providing a reference framework for interpreting changes in the plasma proteome^1,2^. These studies established that blood plasma contains molecular information derived from multiple organs and suggested that circulating proteins could serve as reporters of tissue physiology. However, whether coordinated changes in these proteins quantitatively reflect organ status during disease, and whether such relationships are conserved across disease models and species, remains poorly understood.

Sepsis is defined as life-threatening organ dysfunction caused by a dysregulated host response to infection^3^ and provides a relevant setting to address this question. Sepsis causes dynamic and heterogeneous dysfunction across multiple organs, accompanied by systemic inflammation, immune dysregulation, vascular dysfunction, and tissue injury^3–6^. This complex pathophysiology gives rise to overlapping molecular trajectories across organs and is accompanied by altered protein exchange between tissues and the circulation^7–9^. Recent advances in mass spectrometry-based proteomics have enabled high-resolution profiling of the plasma proteome, revealing protein signatures associated with sepsis etiology, clinical phenotypes such as organ failure, and disease severity^10–13^. Complementary work in experimental models further demonstrate that sepsis disrupts the homeostasis of tissue-derived plasma proteomes indicating that tissue-derived plasma proteins could provide quantitative measures of organ status in sepsis^7^. Direct sampling of affected organs is generally not clinically feasible in patients with sepsis, therefore circulating tissue-derived proteins could provide minimally invasive surrogate measures of organ dysfunction and injury.

Here, we hypothesized that tissue-derived plasma proteins constitute conserved molecular reporters of organ status and that these quantitative signatures are preserved across species despite differences in pathogens, experimental models, and clinical heterogeneity. To test this hypothesis, we integrated more than 1,500 proteome maps spanning six murine models of bacterial sepsis, a baboon sepsis model, and a human sepsis cohort within a cross-species proteomics framework. By combining tissue-resolved plasma protein annotations with longitudinal tissue and plasma proteomics, we quantified tissue-derived plasma signatures throughout disease progression and related them to molecular and functional measures of organ perturbation. We show that infection-associated remodeling of tissue proteomes was accompanied by increased levels of tissue-derived proteins in the circulation and that a conserved subset of these circulating signatures correlates with organ injury and disease severity across mice, baboons, and humans.

## Results

### A cross-species framework links tissue proteomes to circulating plasma proteins

To investigate whether circulating tissue-derived proteins quantitatively report organ status during disease, we established a cross-species proteomics framework integrating longitudinal organ and plasma proteomes from experimental mouse models with plasma proteomes from baboons and human patients (**Figure 1A**). The framework combines standardized data-independent acquisition mass spectrometry^14^ (DIA-MS), cross-species orthologue mapping, and tissue-resolved plasma protein annotation to enable direct comparison of organ and circulating proteomes across species and disease progression.

**Figure 1.**
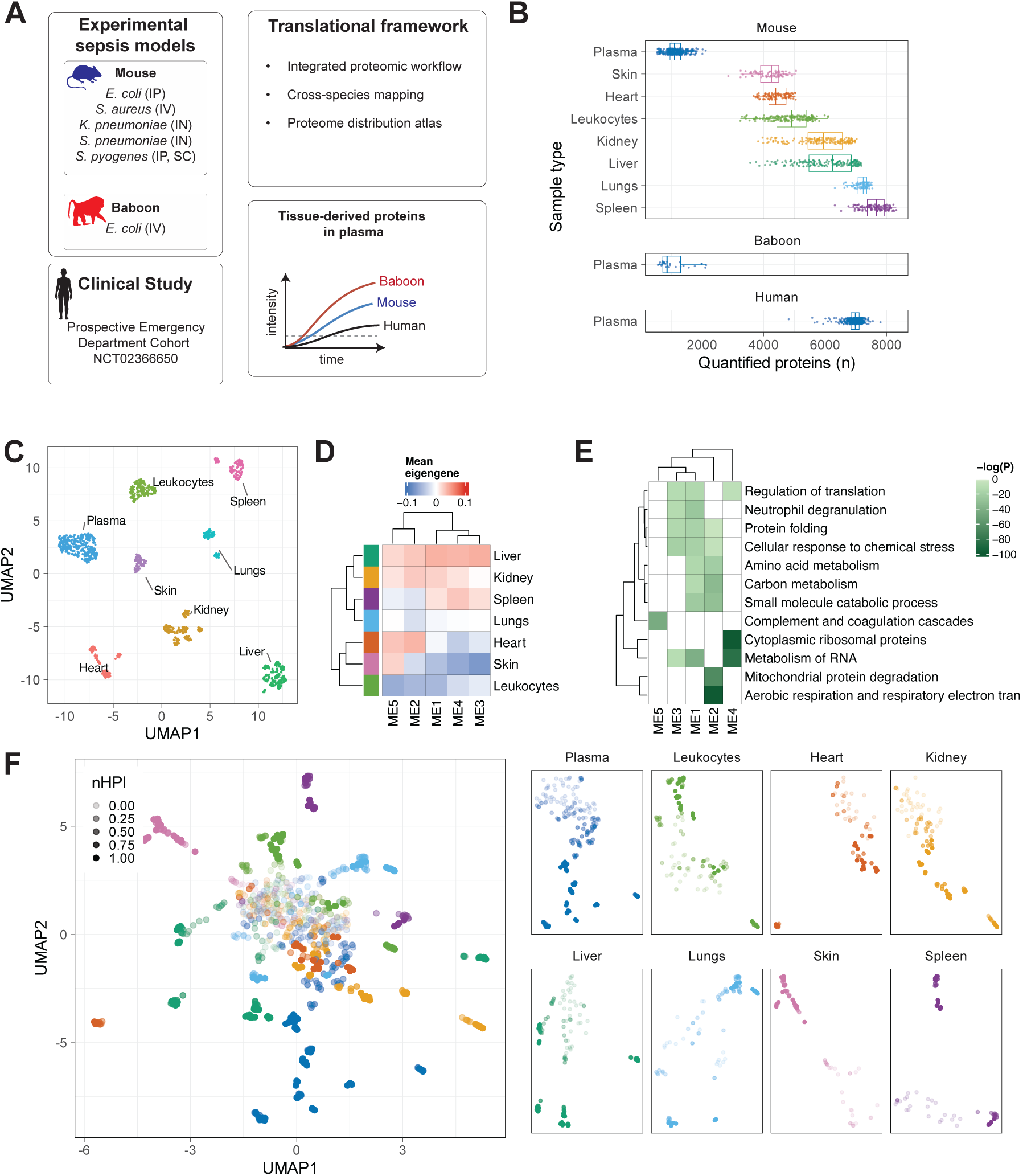
Cross-species sepsis framework and tissue-resolved murine proteome maps. (A) Schematic overview of the integrated study design, incorporating six murine sepsis models, one baboon sepsis model, and a prospective human sepsis cohort (NCT02366650). The study includes proteomic profiling across seven murine tissue types and blood plasma from mouse, baboon and human. The proteomics data was analyzed using a translational framework including an integrated proteomic workflow, cross-species tracking of tissue-derived proteins in plasma. Abbreviations: IP = intraperitoneal, IV = intravenous, IN = intranasal, SC = subcutaneous. Organism silhouettes were obtained from PhyloPic (https://www.phylopic.org/), CC0 1.0. (B) Distribution of proteome coverage across sample types, including mouse tissues and plasma, baboon plasma, and human plasma from the clinical cohort. Box plots display median proteome coverage per sample type, with boxes representing the interquartile range (IQR), horizontal lines indicating the median and whiskers extending to 1.5 × IQR (C) Global murine proteomic relationships across 1210 samples visualized by UMAP using 9,322 quantified proteins. Each point represents an individual sample and is positioned according to similarity in protein abundance profiles. Colors indicate sample type. (D) Protein co-expression modules across murine samples. Proteins displaying synchronized abundance across samples were grouped into modules using weighted gene co-expression network analysis (WGCNA). Initial WGCNA filtering excluded all plasma samples, and the analysis covered 1,822 proteins quantified across 906 samples. WGCNA identified five modules, ME1–ME5, containing 759, 286, 201, 100 and 72 proteins; 404 proteins were not assigned to any module. Each module is summarized by its eigengene, a single score for the module’s overall abundance in a sample. The heatmap shows the mean eigengene per sample: red means higher than average and blue means lower. Rows and columns are hierarchically clustered. (E) Pathway and Gene Ontology enrichment (Metascape) for the proteins in each WGCNA module in (D). Color intensity shows enrichment significance (−log₁₀ P), and white denotes not enriched. Representative non-redundant terms are shown. (F) UMAP projection of samples using protein abundances scaled relative to batch-matched uninfected controls. A total of 846 samples without therapeutic interventions were included. The same protein features as in (C) were used followed by restriction to proteins quantified in more than 4 sample types (n = 4290). Point transparency reflects normalized hours post infection (nHPI) calculated as hours post infection divided by the maximum time point within each experimental batch. Each point represents a sample and is colored by sample type. Faceted panels on the right show individual sample types using the same UMAP coordinates as the combined projection. The projection enables visualization of temporal proteomic responses across tissues on a common normalized scale.

The experimental resource comprised 1,210 proteome maps generated from 304 mice across six bacterial sepsis models representing different infection routes, disease trajectories and five pathogens including *Escherichia coli*, *Streptococcus pyogenes*, *Staphylococcus aureus*, *Klebsiella pneumoniae*, and *Streptococcus pneumoniae*^15–18^. Seven tissue and cellular compartments were profiled together with physiological and pathological measurements such as bacterial burden, cytokine concentrations, immune cell composition, and histopathology (**Figure 1A**, **Table 1-2, S1**). To extend the framework beyond murine models, we incorporated longitudinal plasma proteomes from a baboon model of *E. coli* sepsis^19^ together with plasma proteomes from 317 patients from the prospective HERO cohort (ClinicalTrials.gov, NCT02366650), an emergency department-based observational study of adults with suspected sepsis^20,21^.

**Table 1.** *Infection cohorts and experimental designs included in the study*.

| Cohort | Host / pathogen | Sampling time HPI | Infection route | Subjects, n | Experiments, n** |
|---|---|---|---|---|---|
| SC-Spy | Mouse C57BL/6J<br>*S. pyogenes* AP1 | 0, 6, 12, 24, 36 | Subcutaneous | 76 | 3 |
| IP-Eco | Mouse C57BL/6J<br>*E. coli* O18:K1 | 0, 6, 12, 18 | Intraperitoneal | 129 | 4 |
| IV-Sau | Mouse C57BL/6<br>*S. aureus* SA300/TCH1516 | 0, 6, 12, 24 | Intravenous | 20 | 1 |
| IN-Kpn | Mouse C57BL/6<br>*K. pneumoniae* | 0, 6, 16, 40 | Intranasal | 30 | 1 |
| IN-Spn | Mouse C57BL/6<br>*S. pneumoniae* | 0, 6, 16, 40 | Intranasal | 24 | 1 |
| IP-Spy | Mouse C57BL/6<br>*S. pyogenes* AP1 | 0, 24 | Intraperitoneal | 25 | 1 |
| Baboon | Baboon<br>*E. coli* B7-086a:K61 | -0.5-24* | Intravenous | 5 | 1 |
| Human | Human<br>Suspected infection/sepsis | ED admission |  | 351 |  |

Abbreviations: HPI, hours post-infection; ED, emergency department.
\*Longitudinal sampling varying by subject.
\*\*Experiments denote independent biological infection studies performed using the same pathogen and infection route. The number of sampled times and/or collected sample types varied between experiments. Details are in Table S1.

**Table 2.** *Proteomics sample composition, data sources, and mass spectrometry platforms by cohort*.

| Cohort | Sample types, n | Total samples, n | Reference / MS data source | Mass spectrometer* |
|---|---|---|---|---|
| SC-Spy | P74; K24; Li52; S75; Sk74 | 299 | Bratanis et al. 2026<sup>18</sup> | Q Exactive HF-X |
| IP-Eco | P124; Le83; Lu23; H67; K96; Li66; S95 | 554 | Mohanty et al. 2023<sup>15</sup> | Q Exactive HF-X |
| IV-Sau | P19; H19; K20; Li19; S20 | 97 | Sorrentino et al. 2022<sup>16</sup> | Q Exactive HF-X |
| IN-Kpn | P30; Le29; Lu30 | 89 | This study | Q Exactive HF-X |
| IN-Spn | P24; Le24; Lu24 | 72 | This study | Q Exactive HF-X |
| IP-Spy | P25; H25; Li25 | 75 | Toledo et al. 2023<sup>17</sup> | Q Exactive HF-X |
| Baboon | P29 | 29 | Keshari et al. 2017<sup>19</sup> / This study | Q Exactive HF-X |
| Human | Pe351 | 363 | Kahn et al. 2019<sup>20</sup> / This study | Orbitrap Astral Zoom |

Abbreviations: P, neat plasma; Pe, P2 enriched plasma; Le, leukocytes; Lu, lungs; H, heart; K, kidney; Li, liver; S, spleen; Sk, skin. Sample counts represent MS data files/samples.
\*From Thermo Fisher Scientific.

Because the datasets originated from multiple studies performed over several years, all DIA data from experimental models were reprocessed using an integrated computational workflow with identical extraction parameters, standardized quality-control procedures, and a common statistical framework (see material and methods). To enable direct comparison of circulating tissue-derived proteins across species, proteins were first mapped to orthologous groups using FastOMA^22^. Tissue and cell origins were then assigned using our recently established tissue-resolved human plasma proteome atlas^1^. Based on the assumption that organ-to-plasma protein relationships are broadly conserved, this strategy enabled identification of circulating proteins specifically associated with individual organs or cell types and provided a common biological framework for cross-species comparisons.

Application of the unified workflow resulted in the quantification of 12,223 mouse proteins, with a median of nine peptides per protein across the 1,210 murine samples (**Figure 1B**). In plasma, approximately 2,000 - 2,200 proteins were quantified in mouse and baboon neat plasma, while bead-based plasma enrichment increased the number of identified proteins in human plasma to nearly 9,000 proteins (**Figure 1B**), enabled by dynamic range compression by nanoparticle coronas^23–26^. Together, these analyses demonstrate that the framework enables direct comparison of tissue and circulating proteomes across experimental models and species.

### Organ proteome remodeling generates tissue-derived plasma signatures

To determine the relationship between organ dysfunction, proteome remodeling and the altered levels of tissue-derived proteins in the circulation, we first characterized the sepsis-induced proteome remodeling in all organs across the experimental murine model systems including plasma (n=296), liver (n=185), lung (n=77), kidney (n=168), heart (n=111), spleen (n=115), and leukocytes (n=160). Projection of the integrated murine proteome atlas using uniform manifold approximation and projection (UMAP) demonstrated that samples clustered primarily according to tissue type rather than batch effects or infection models, confirming that tissue-specific proteome organization was preserved across the murine dataset (**Figure 1C**). To further characterize the core proteome, we analyzed protein co-abundance across all samples, an approach previously shown to reflect protein complexes and structural organization across tissues^27^. Weighted Gene Co-expression Network Analysis (WGCNA)^28^ identified five modules of co-abundant proteins (ME1–ME5) (**Figure 1D**). Functional enrichment analysis revealed coherent biological processes aligned with organ-specific functions, including metabolic processes (ME5/ME3), mitochondrial function (ME2) and immune related pathways (ME1, ME3, ME5) (**Figure 1E**), demonstrating that the integrated resource retained the functional architecture of individual organs despite combining multiple experimental studies.

Having established the baseline tissue organization, we next examined how organ proteomes changed during sepsis. Visualizing the proteome trajectories using UMAP revealed a progressive, time-dependent remodeling of every organ proteome, with endpoint samples consistently showing the largest deviation from healthy controls (**Figure 1F**). Although the magnitude and kinetics of the response differed between pathogens and tissues, each organ followed a characteristic disease trajectory, indicating that sepsis induces coordinated but organ-specific molecular remodeling.

In the next step, we quantified the murine protein abundance changes as a function of normalized disease progression across tissues and models, to identify molecular pathways underlying these trajectories. To ensure robust cross-model comparisons, subsequent analyses were restricted to sample types represented in at least three murine sepsis models (plasma, lung, liver, leukocytes, kidney and heart). Temporal protein abundance changes were assessed by fitting linear models relating protein intensity to time post-infection for each model and sample type, using consensus correlation to account for repeated biological experiments (see **Table 1**). To facilitate comparisons of disease progression across models with different experimental timelines, hours post-infection (HPI) were normalized to the maximum HPI within each model, generating normalized time post-infection (nHPI). Differentially abundant proteins were classified based on the consistency of their abundance changes across models during disease-progression. Proteins displaying concordant regulation across all models for a given sample type were defined as conserved responses, whereas proteins with model-specific or directionally discordant regulation were defined as divergent responses (**Figure 2A**). In total, 1,153 proteins formed a conserved response shared across experimental models, whereas 3,127 proteins exhibited context-dependent regulation (**Table S2**).

**Figure 2.**
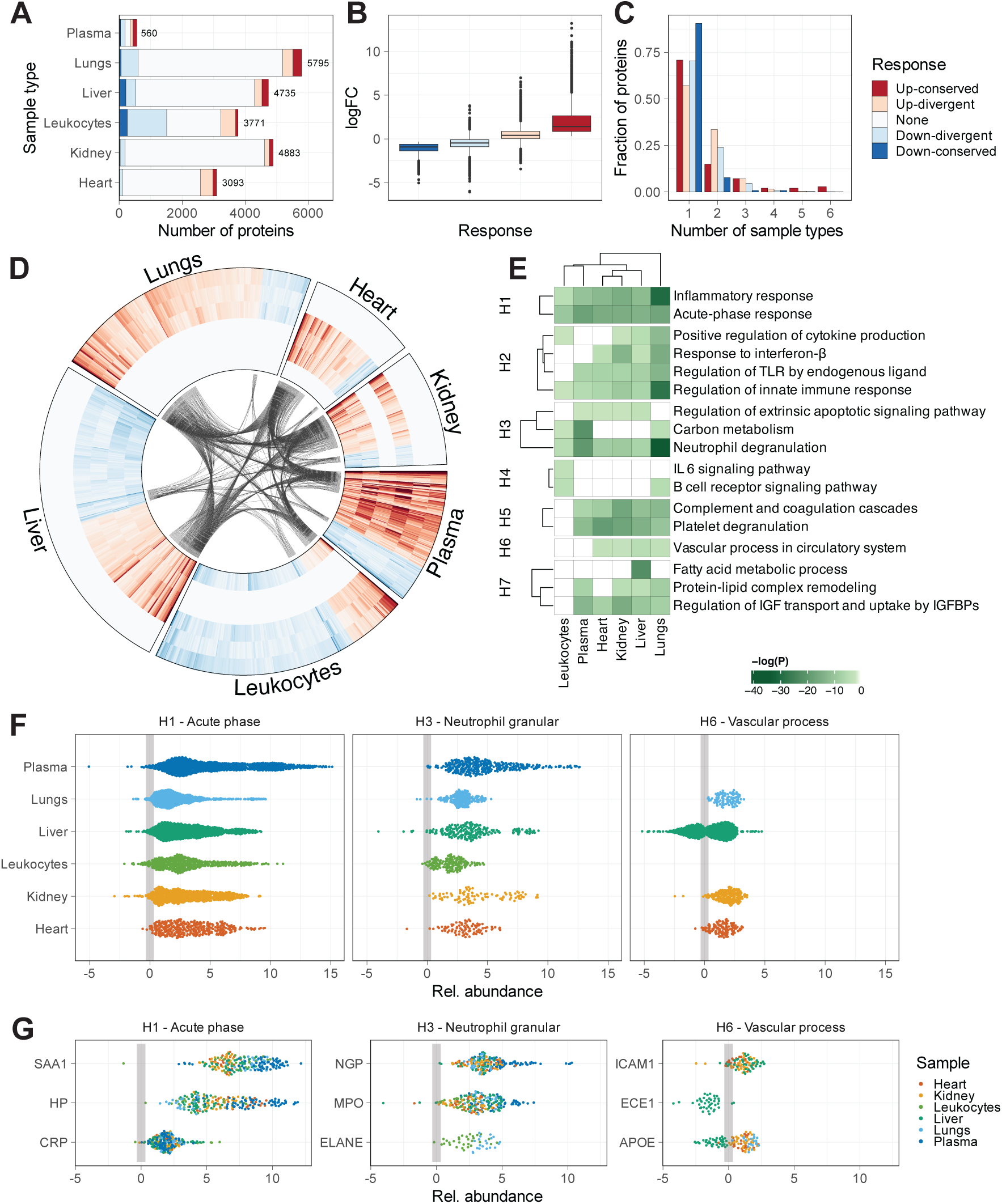
Conserved proteomic responses across murine sepsis models. (A) Stacked bar plots displaying the count of differentially abundant proteins (DAPs) per sample type. DAPs were identified using linear models of protein abundance across normalized time post-infection (nHPI) within each sepsis model and sample type. Only sample types represented in at least three murine sepsis models were included. Proteins exhibiting consistent directional changes across models were classified as conserved, whereas proteins with model-specific responses were classified as divergent. Red colors indicate proteins with increased protein abundance, blue decreased protein abundance and white color indicates stable proteins. Divergent and conserved responses are indicated by color shadings. The x-axis numbers indicate the total number of quantified proteins per sample type. (B) Boxplots showing the distributions of log_2_-foldchanges (logFC) for proteins classified as in (A). (C) Fraction of differentially abundant proteins shared across the indicated number of sample types (*x*-axis) for proteins classified as in (A). (D) Proteins showing the same directional changes across all sample types were defined as the conserved response and visualized using a circular heatmap. Each segment of the plot represents a sample type where the segment arc length is proportional to the number of proteins. The six concentric tracks inside the segments represent the individual murine sepsis model, ordered from outside to inside: IN-Kpn, IN-Spn, IP-Eco, IP-Spy, IV-Sau, and SC-Spy. Some sample type and model combinations have missing data and is represented as a complete white track within a segment. The track colors indicate the model logFC against batch-matched uninfected controls where red indicates increased abundance and blue decreased. The black connecting lines in the middle of the graph represent proteins regulated across multiple sample types. Within each segment, proteins are ordered by the number of sample type connections and subsequently by mean logFC, (E) Functional enrichment analysis of the conserved response from (D) using Metascape. The metascape terms were manually grouped into seven biological hallmarks: H1: Systemic inflammation; H2: Innate Immunity Reponses; H3: Organ damage; H4: Altered Immune Cell Signatures; H5: Coagulation and complement system activation; H6: Vascular dysfunction and H7: Metabolism alterations. The color scale represents −log_10_-transformed enrichment p-values. (F) The direction and the magnitude of protein abundance changes for selected Metascape term members, H1-Gene ontology GO:0006953 ‘Acute-phase response’, H3 – Reactome ‘R-MMU-6798695 ‘Neutrophil degranulation’ and H6 -Gene ontology GO:0003018 ‘Vascular process in circulatory system’, from (E) are shown using violin plots. The *x*-axis shows relative protein abundance the final experimental time point (nHPI = 1) and is scaled relative to batch-matched uninfected controls. Each dot represents an individual sample and protein pair displayed using quasirandom jitter. The grey band indicates the ±log_2_(1.25) logFC region used to define the conserved response. (G) Visualization of representative proteins from (F) where individual proteins are shown on the y-axis and sample types indicated with color for each protein. Colors, jitter, and the grey logFC region are as described in (F). SAA1: Serum amyloid A-1 protein. HP: Haptoglobin, CRP: C-reactive protein, NGP: Neutrophilic granule protein, MPO: Myeloperoxidase, ELANE: Neutrophil elastase, ICAM1: Intercellular adhesion molecule 1, ECE1: Endothelin-converting enzyme 1, APOE: Apolipoprotein E.

Conserved proteins displayed larger and more consistent abundance changes compared to the model-specific proteins and showed a unified directional change across all models (**Figure 2B-D**), indicating the existence of a common molecular response to severe bacterial infection despite substantial differences in pathogens and experimental design. Functional enrichment analysis identified multiple significant pathways among conserved proteins. Related enrichment terms were manually curated into seven higher level biological programs representing H1: Systemic inflammation; H2: Innate Immunity Reponses; H3: Organ damage; H4: Altered Immune Cell Signatures; H5: Coagulation and complement system activation; H6: Vascular dysfunction and H7: Cellular metabolism (**Figure 2E-G; Figure S1-S2**). Together, these conserved programs define a core molecular response to sepsis that is preserved across organs and experimental models.

Among these hallmarks, inflammatory remodeling represented the dominant response. Acute-phase proteins and inflammatory mediators increased markedly across all organs and cell populations, accompanied by activation of cytokine signaling and interferon-responsive pathways (**Figure 2E-G**). In parallel, proteins related to carbon metabolism increased in plasma (**Figure S1:H3**). This group of proteins included LDHA (**Figure S2:H3**), a cytosolic enzyme widely used as a non-specific marker of cell damage^29,30^, suggesting that organ remodeling is accompanied by release of tissue-derived proteins into the circulation. This relationship was further supported by enrichment of vascular dysfunction pathways (**Figure S1:H4**), including increased plasma PRG4, a suggested marker of endothelial glycocalyx disruption^31^, together with widespread alterations in coagulation and complement pathways (**Figure S1:H5-H6**). These findings suggest that sepsis-associated vascular injury provides a mechanistic link between tissue remodeling and the appearance of tissue-derived proteins in plasma.

### Tissue-derived plasma proteomes track disease severity and organ injury

The preceding analyses demonstrated that sepsis induce coordinated remodeling of tissue proteomes accompanied by the appearance of tissue-specific proteins in murine plasma. We next asked whether these circulating proteins quantitatively were linked to organ injury and disease progression. To address this question, we focused on human orthologous protein groups using tissues and cell-assigned proteins from our previously published tissue-resolved human plasma proteome atlas ^1^. These proteins enable identification of circulating proteins originating from individual organs and establish a common annotation framework for cross-species comparisons (**Figure 3A**).

**Figure 3:**
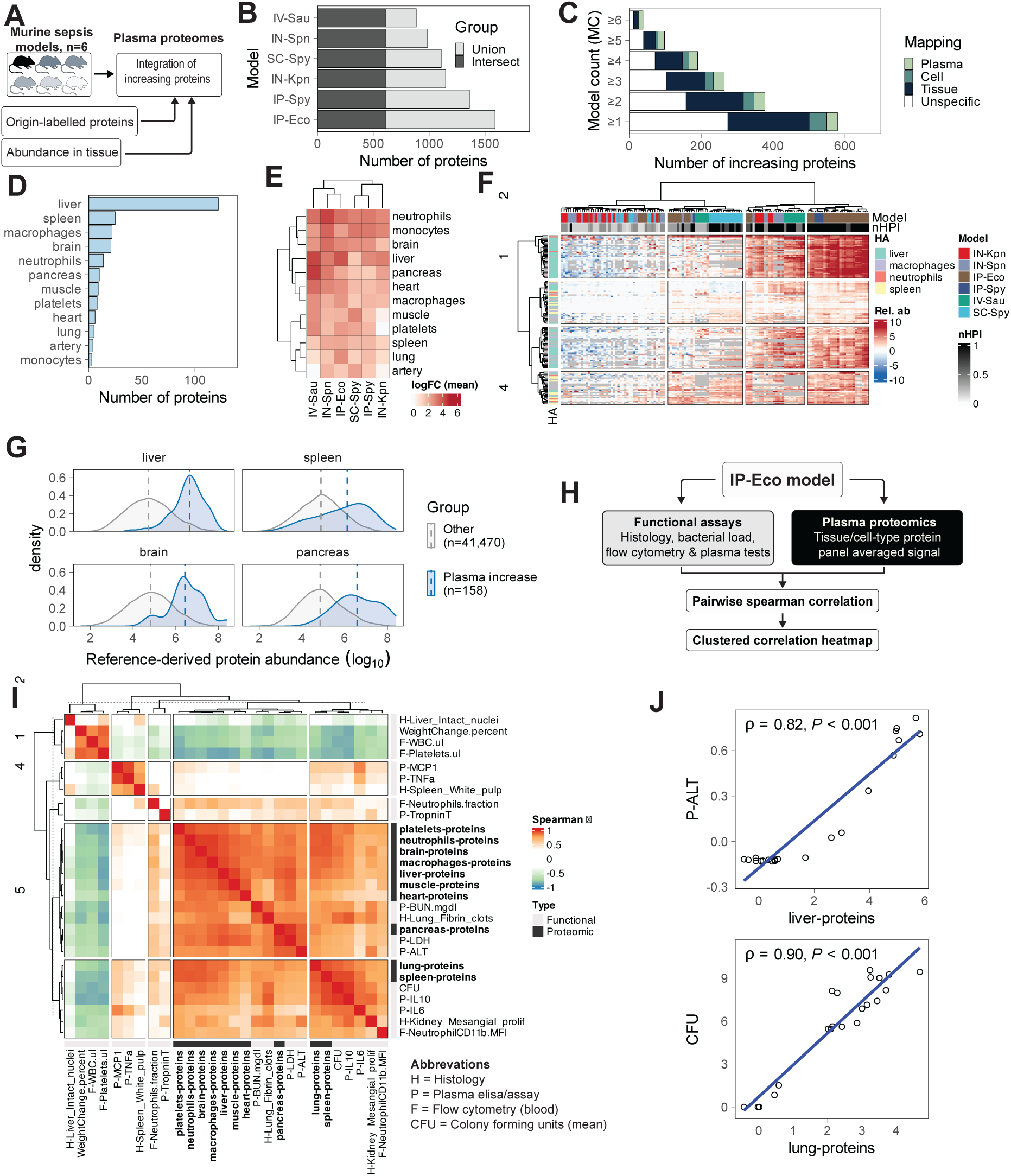
Accumulation of circulating tissue and cell derived proteins in murine sepsis plasma. (A) Plasma proteomes from six murine sepsis models were analyzed to identify proteins that increased during infection followed by integration across models to define a comprehensive plasma response. The regulated proteins were assigned to their tissue and cell-type origins based on annotations published human atlas resource^1^ (Origin labelled proteins) and were also mapped to an external mouse tissue proteome resource to determine protein abundance (Abundance in tissue). (B) Stacked bar graph showing the number of quantified plasma proteins in each model. The dark grey bar represents the number of proteins that were quantified in all six models (intersection; n = 613). The light grey bar represents the number of proteins that were quantified in five or less models (n=934). (C) The plasma proteome was integrated across the six infection models based on the direction and consistency of protein changes over time, without restricting the analysis to proteins quantified in all models. The bar graph shows the number of proteins that increased significantly across different model counts (MC), where MC denotes the number of models in which a protein independently showed a significant increase. Counts are cumulative, ranging from proteins increased in at least one model (MC ≥1) to those increased in all six models (MC ≥6). Bar segments are colored according to Human Protein Atlas (HA) origin category: plasma, cell-type-specific, tissue-specific, or unspecific. Proteins without a mapped human orthologue are excluded. (D) The significantly increasing proteins from (C) with origin-mapped annotations were further categorized by individual organ or cell type according to the Human Protein Atlas (HA). The graph shows the number of proteins assigned to each organ or cell type among the specifically annotated proteins that increased significantly during infection in at least one experimental model (MC ≥1). (E) Heatmap showing the mean log_2_ fold change (logFC) of proteins circulating in plasma across tissue- and cell-type-specific categories and infection models. Each cell represents the mean limma-derived logFC at the endpoint (nHPI = 1) for proteins associated with the indicated tissue or cell type (rows) in each infection model (columns), based on Human Protein Atlas (HA) annotations. Means were calculated across origin-mapped proteins, MC ≥1, assigned to each tissue or cell type. Missing values were omitted. (F) Heatmap showing abundance patterns of tissue- and cell-type-associated proteins in plasma that consistently increased across more than three infection models (MC ≥3). Columns represent individual plasma samples and rows represent proteins. Colors indicate the log_2_ relative abundance of each protein compared with batch-matched uninfected controls (nHPI = 0) of the corresponding infection model. Baseline samples are not displayed, and grey indicates missing values. Proteins and samples were independently hierarchically clustered and divided into four clusters each. Annotation bars indicate the infection model, normalized time post infection (nHPI), and the tissue or cell type associated with each protein according to the Human Protein Atlas (HA). (G) Protein abundance of proteins that increase in septic plasma in reference tissue abundance derived from an external mouse tissue proteome resource. Density distributions show reference protein abundances in mouse liver, spleen, brain (frontal lobe), and pancreas obtained from Giansanti et al^32^. Proteins in the reference dataset were matched by accession number to proteins identified in this study. Within each tissue, “Plasma increase” denotes proteins that increased significantly in plasma in at least one infection model (MC ≥1) and were associated with the corresponding tissue (total n = 158), whereas “Other” comprises all remaining protein quantifications in the reference dataset (total n = 41,470). Dashed lines indicate the median intensity for each group, and curves represent kernel density estimates of the protein abundance distributions. (H) Schematic illustration of the workflow used to relate changes in circulating tissue- and cell-type-specific proteins to indicators of organ damage in the intraperitoneal *E. coli* (IP-Eco) infection model. This model included complementary measurements of organ and systemic responses, comprising functional assays, histopathology, bacterial load, established plasma biomarkers, and flow cytometry analysis of cell populations. Tissue- and cell-type-specific proteins that increased significantly in plasma during infection were grouped into organ-specific protein panels based on their Human Protein Atlas (HA) annotations. For each organ panel, the mean protein intensity was calculated for each sample and correlated with the corresponding functional, histopathological, microbiological, biomarker, and cellular measurements using Spearman correlation. The resulting associations are displayed as a correlation heatmap in (I). (I) Heatmap showing the Spearman correlations obtained using the approach illustrated in (H). Correlations were calculated between the tissue- and cell-type-specific protein signatures (bold, “-proteins”) and functional, histopathological, microbiological, plasma biomarker, and cellular measurements from the IP-Eco model (n = 23 mice). Colors indicate the strength and direction of the Spearman correlation. Rows and columns were hierarchically clustered, and each divided into five clusters to identify groups of protein signatures and measurements with similar correlation patterns. H, histology; P, plasma ELISA or clinical chemistry assay; F, blood flow cytometry; CFU, colony-forming units (mean across organs). (J) Representative examples of associations identified in (I). Scatter plots show the relationship between the liver-specific protein signature and plasma alanine aminotransferase (P-ALT) (top), and between the lung-specific protein signature and bacterial load (bottom). Each point represents an individual mouse. Spearman’s correlation coefficient (ρ) and corresponding P value are shown for each association. Lines indicate linear fits and are included to visualize the direction of the relationships.

Because the previous murine plasma analysis was limited to proteins quantified across all animal models, we repeated the nHPI temporal trend analysis separately for each mouse model, allowing proteins to be evaluated independently within each model to increase plasma proteome coverage (**Figure 3B**). Across models, 671 proteins out of 1567 in total showed an overall increase during infection, based on combined P values using Fisher’s method, a concordant mean effect direction, and consistent model-level changes. For each increasing protein, we then counted the number of models in which it increased significantly and defined this as the model count (MC). Proteins were subsequently linked to their tissue and cell-type origins using orthologue mapping to a tissue-resolved human plasma proteome atlas ^1^ (**Table S5**). This approach substantially expanded the number of increasing, origin-mapped proteins from 21 proteins shared across all six models (MC ≥6) to 275 proteins detected in at least one model (MC ≥1) (**Figure 3C**). These proteins were widely spread across different tissue types, including liver, brain, muscle, spleen, and immune cell populations (**Figure 3D**). Most of these tissue- and cell-derived proteins increased across multiple experimental models, indicating a common plasma response across different pathogens and infection routes (**Figure 3E**).

To characterize the time-dependent dynamics of these origin-mapped proteins, we focused on 131 tissue- and cell-enriched proteins detected in at least three experimental models (MC≥3) (**Figure 3F**). Disease progression was accompanied by a marked increase of tissue-derived proteins in plasma across multiple origins, where liver-labeled proteins were among the most prominent contributors to this response. The progression was also associated with increasing plasma abundance of proteins linked to multiple tissue and cellular compartments, including myeloid cells, brain, pancreas, heart, spleen, lung, and muscle consistent with a systemic host response and activation of the innate immune response. To further characterize the circulating tissue-derived proteins, we determined their abundance in their corresponding tissues of origin. Comparison of proteins increased in plasma in at least one model (MC ≥1) with a reference mouse tissue proteome atlas^32^ showing that these proteins were among the more abundant proteins in their respective tissues of origin (**Figure 3G**). This suggests that tissue abundance contributes to the detectability of tissue-derived proteins in plasma. Together, these findings demonstrate that experimental sepsis is associated with a broad and reproducible increase in organ- and cell-specific proteins in the circulation.

We next asked whether these origin-mapped plasma signatures quantitatively reflect tissue injury. Tissue- and cell-enriched plasma proteome responses relative to uninfected controls were aggregated into organ-specific signature panels by calculating the mean response of all constituent proteins within each sample and compared with independent functional measures of disease severity, including bacterial burden, histopathology, circulating cytokines, blood urea nitrogen (BUN), hematological parameters, and body weight^15^ (**Figure 3H**). Pairwise correlations were calculated across all variables from the intraperitoneal *E. coli* (IP-Eco) model between the time-resolved organ-plasma panel signatures and the functional measures derived from the same animals. The resulting correlation coefficients (Spearman’s ρ) were hierarchically clustered and visualized as a heatmap (**Figure 3H-I**), showing a strong concordance with established measures of disease severity (**Figure 3I**). Liver signatures closely tracked plasma alanine aminotransferase (P-ALT) concentrations, while lung-derived proteins correlated with bacterial burden and histopathological injury (**Figure 3J**). Across all organs, signature abundance increased with bacterial dissemination, tissue pathology, BUN, and circulating IL-6 and IL-10 concentrations (Spearman’s ρ ≥ 0.78), while inversely correlating with body weight, platelet counts, and leukocyte numbers (ρ ≤ -0.70), all established indicators of progressive sepsis.

Collectively, these findings demonstrate that tissue-derived plasma proteins quantitatively reflect organ status in sepsis rather than merely representing passive consequences of vascular leakage and systemic inflammation. The coordinated increase of organ-specific proteins in plasma provides a systems-level readout of tissue injury that reflects disease severity and establishes the conceptual basis for cross-species monitoring of organ dysfunction.

### Tissue-derived plasma signatures are conserved in a baboon sepsis model

Having established that tissue-derived plasma proteins quantitatively reflect organ injury in murine sepsis, we next investigated whether these signatures extend to other mammalian experimental models. We therefore analyzed longitudinal plasma proteomes from baboons challenged with a lethal dose of *E.* coli (see **Tables 1-2**), resulting in sepsis with progressive organ dysfunction^19^. Compared with mouse IP-Eco, the baboon model used a higher bacterial dose (10¹⁰ vs. approximately 5 × 10⁵ CFU/kg) administered intravenously. We applied the same tissue- and cell-based annotation framework to the baboon plasma proteome, as described above and compared temporal responses between mouse and baboon (**Figure 4A)**.

**Figure 4:**
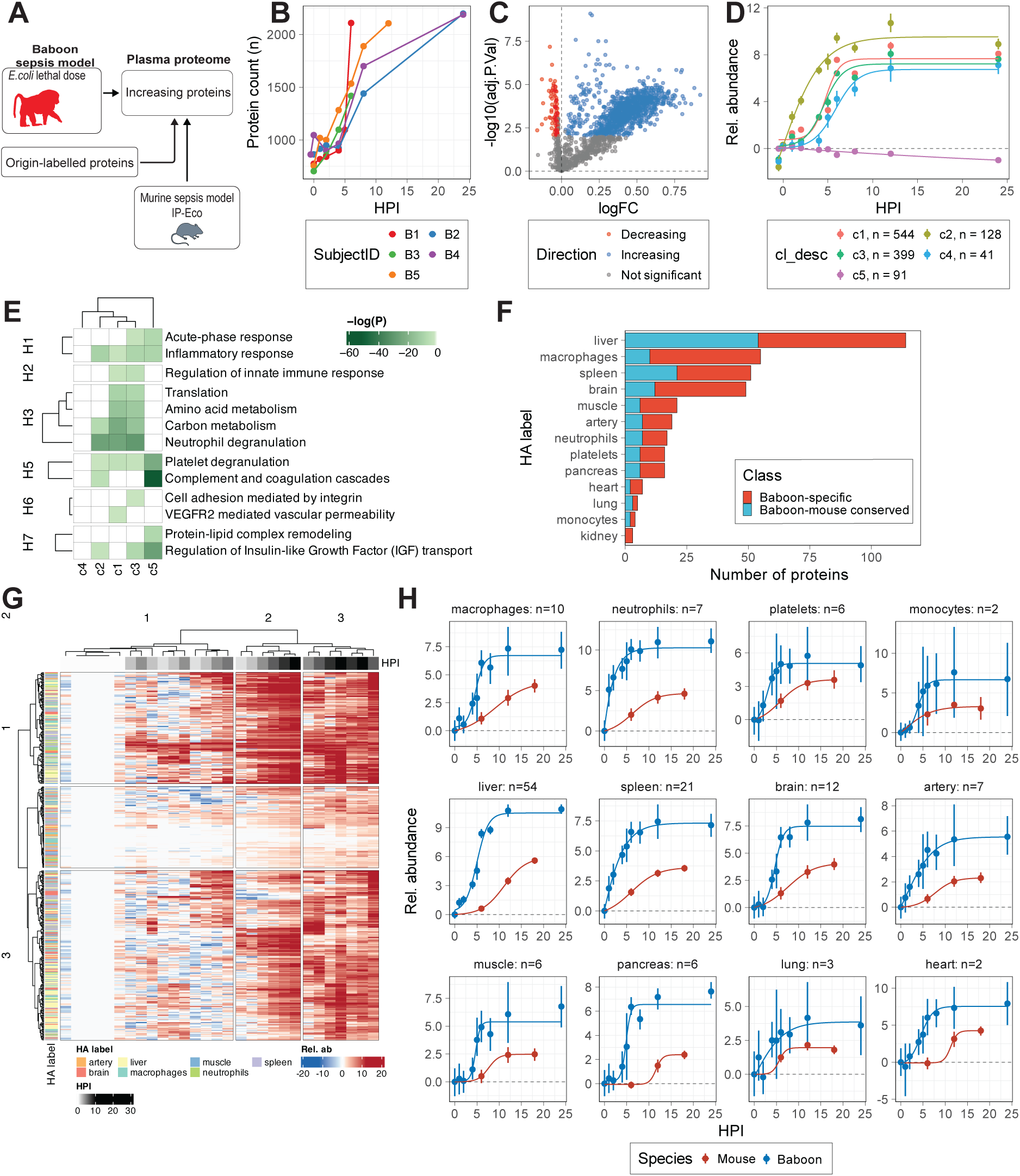
Elevated levels of circulating tissue and cell derived proteins in baboon plasma. (A) Schematic overview of the analysis of tissue- and cell-type-associated proteins in baboon plasma and their cross-species comparison with the murine IP-Eco model. Orthologues between baboon and human proteins were mapped using FastOMA, and tissue and cell-type origins were assigned based on annotations from the indicated published Human Protein Atlas resource (Origin-mapped proteins, HA). Baboon plasma samples were obtained from the indicated published study, in which animals were challenged intravenously with a lethal dose of *E. coli*. (B) Number of baboon plasma proteins quantified at each hour post infection (HPI) during longitudinal sampling. Each line represents an individual animal. (C) Volcano plot showing differential abundance of baboon plasma proteins over the course of infection, with HPI included as a covariate. The x-axis shows Benjamini–Hochberg-adjusted P values and the y-axis shows the log2 fold change per unit increase in HPI. Point colors indicate the direction of change for significantly altered proteins (adjusted P < 0.01). (D) Temporal abundance patterns of the differentially abundant proteins identified in (C). Proteins were hierarchically clustered using correlation distance and Ward.D2 linkage and divided into five clusters (*k* = 5). For each cluster, points represent the bootstrapped mean and 95% confidence interval of the relative abundance across member proteins at each sampled time point. Relative abundance is expressed as the log2 fold change of each protein compared with its pre-infection baseline. Solid curves represent four-parameter log-logistic (L.4) fits and summarize the temporal response of each cluster. (E) Functional enrichment analysis of proteins belonging to the clusters identified in (D), performed using Metascape. Enriched baboon terms were aligned with the murine response hallmarks defined in Figure 3E: H1, systemic inflammation; H2, innate immune responses; H3, organ damage; H5, coagulation and complement system activation; H6, vascular dysfunction; and H7, metabolic alterations. The color scale represents −log10-transformed enrichment P values. H4 omitted as it was not detected a significant in the blood plasma from the baboon model. (F) Number of baboon plasma proteins that increased significantly during infection and were assigned to specific tissue or cell-type origins. Proteins were classified as baboon–mouse conserved (blue color) when the corresponding orthologue also increased significantly in the murine IP-Eco model. The remaining proteins were classified as baboon only (red color), indicating that the corresponding mouse orthologue was either not significantly increased or not detected in the IP-Eco plasma proteome. (G) Heatmap showing sample-level relative abundance patterns of baboon plasma proteins with specific HA tissue or cell-type origins (both blue and red protein classes from (F); n = 423 proteins). Columns represent individual plasma samples and are annotated by time post infection (HPI), while rows represent proteins and are annotated by their HA tissue or cell-type origin. Relative abundance (Rel. ab.) is expressed relative to the pre-infection time point. Rows and columns were hierarchically clustered using Ward.D2 linkage. (H) For each HA tissue or cell-type label, temporal trajectories of protein relative abundance of baboon and mouse conserved signatures, red protein classes from (F), are shown for baboon and mouse plasma using the same summary and curve-fitting approach as in (D). The n number above each panel indicates the number of proteins. The dashed line denotes HPI = 0.

Sepsis induced extensive remodeling of the baboon plasma proteome, with more than a fourfold increase in the number of detectable proteins in plasma during disease progression (**Figure 4B**). In total, 1,181 proteins increased significantly following infection, of which 481 could be assigned to a unique tissue or cellular origin based on orthologue mapping and tissue annotation (**Figure 4C**). Temporal clustering revealed that most of tissue-derived proteins belonged to a single dominant response pattern characterized by progressive accumulation throughout disease progression (**Figure 4D, Table S6**). Functional enrichment analysis of the temporal clusters showed marked concordance with the conserved molecular programs identified in septic mouse plasma (see **Figure 2E**), including systemic inflammation, innate immune activation, coagulation, endothelial dysfunction, tissue injury, and metabolic remodeling (**Figure 4E**). In contrast, hallmark H4, representing altered immune cell signatures, was not enriched in either baboon or mouse plasma.

Hierarchical clustering of the origin-mapped plasma signatures across all individuals and time points identified three major response patterns, primarily driven by time post infection (**Figure 4F-G**). Liver-, brain-, spleen-, macrophage-, and neutrophil-derived proteins were prominent contributors to the circulating response, with individual proteins increasing by more than eight log₂-fold in severely affected animals (**Figure 4G**). Although temporal responses were less variable across the six murine infection models (see **Figure 3F**), the overall patterns of tissue-derived protein accumulation were similar between mice and baboons.

To directly assess cross-species conservation, we compared orthologous tissue-derived proteins that increased in both the murine IP-Eco model and the baboon model. Across tissue and cell-of-origin groups, an average of 35% of orthologous proteins showed concordant increases in both species (**Figure 4G**). Conserved signatures derived from the liver, brain, pancreas, skeletal muscle, neutrophils, macrophages, and platelets also displayed highly concordant temporal trajectories, with rapid accumulation during the first 10 hours after infection followed by sustained plateau levels (**Figure 4H**). These findings demonstrate conservation in the tissue and cellular origins of proteins appearing in the circulation during sepsis as well as in their temporal dynamics across mice and baboons.

Together, these findings demonstrate that tissue-derived plasma protein responses associated with organ injury in mice are recapitulated in baboons, supporting the conservation of circulating tissue-derived signatures across mammalian sepsis models.

### Tissue-derived plasma signatures stratify patients with suspected sepsis

Having established that tissue-derived plasma signatures are conserved across experimental mouse and baboon sepsis, we next asked whether these signatures remain detectable and clinically informative in human disease. While animal models provide a controlled environment, clinical application of these signatures is complicated by substantial heterogeneity of human sepsis, including variations in pathogen etiology, disease stage, patient comorbidities, and clinical interventions. We therefore investigated whether tissue-derived plasma proteins reflect organ injury and disease severity in a cohort of patients presenting with suspected sepsis.

To this end, we analyzed the deeply profiled admission plasma proteomes from 317 unique, clinically annotated patients enrolled in the HERO emergency department cohort (NCT02366650). Of these, 46% (n=147) were diagnosed with an infection, 44 % (n=141) had organ dysfunction, 4% (n=14) were admitted to the intensive care unit and 5% (n=17) died within 96 h. Bead-based plasma enrichment increased proteome coverage to nearly 9,000 quantified proteins, including more than 2,500 proteins assigned to specific tissues and cell types based on annotations from the tissue-resolved plasma proteome atlas^1^ (**Figure S4**). Consistent with the experimental models, highly vascularized organs, including liver, brain, spleen, and skeletal muscle, contributed the largest numbers of tissue-derived proteins detected in circulation (**Figure S4**). Mass spectrometry-derived measurements of established biomarkers, including C-reactive protein (CRP) and heparin-binding protein (HBP), showed strong agreement with corresponding immunoassay measurements, supporting the quantitative performance of the bead-based plasma proteomics workflow (**Figure 5A-C)**.

**Figure 5:**
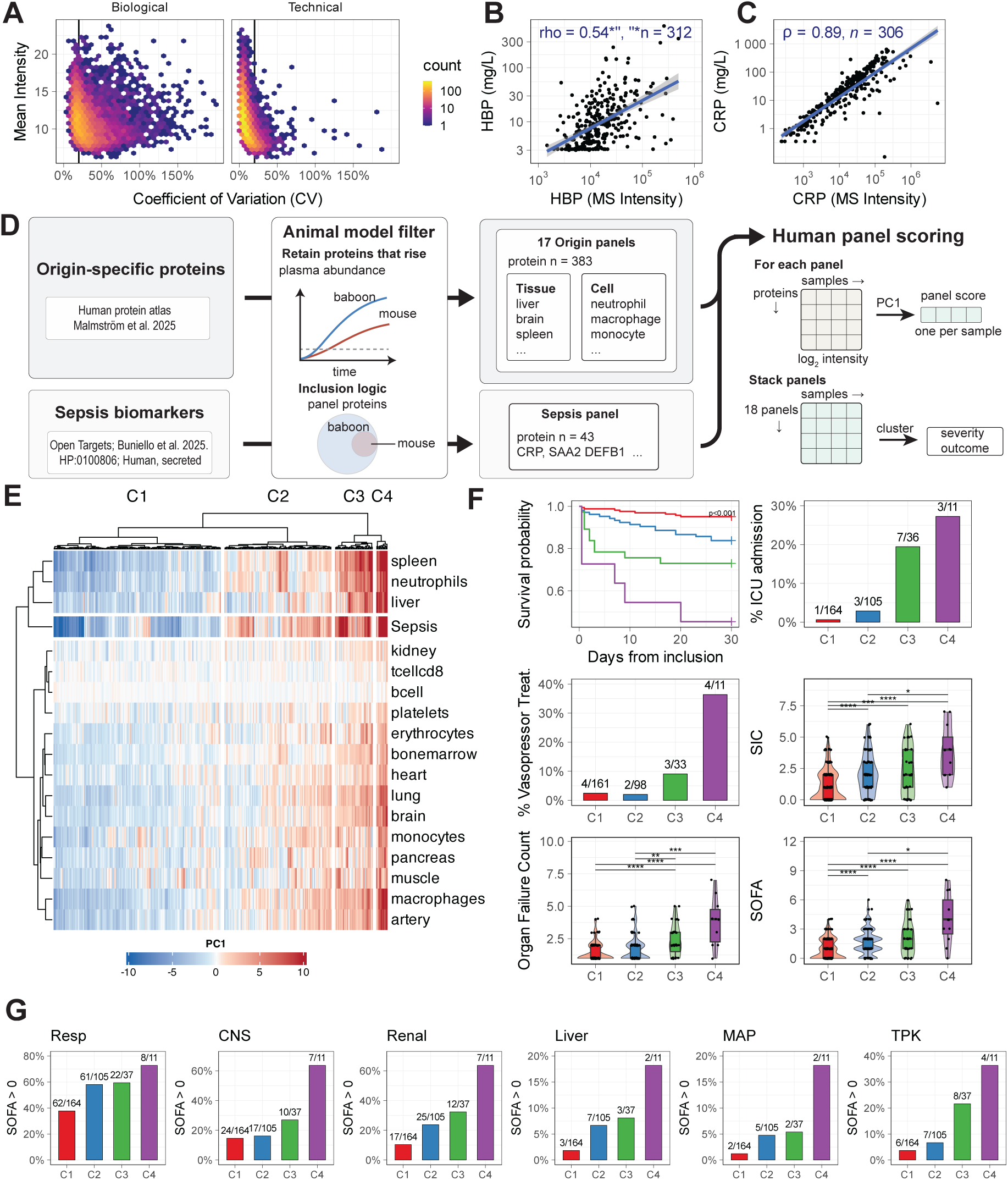
Increased cross-species protein panel levels are associated with sepsis. (A) Technical and biological variability of the plasma protein measurements. Coefficient of variation (CV) is plotted against mean log2 intensity for proteins quantified across 16 repeat injections of a single pooled P2-enriched plasma sample (Technical) and 16 independent biological plasma samples (Biological). The dashed line indicates CV = 20%. The x-axis is truncated at CV = 200% for visualization, excluding 18 proteins with CV > 200%. A total of 6,586 proteins were evaluated. (B–C) Comparison of MS-based protein abundance with immunoassay measurements in plasma samples from patients in the clinical study described in Figure 1A. Scatter plots show the association between MS-based and immunoassay measurements of (B) heparin-binding protein (HBP) and (C) C-reactive protein (CRP). Samples with missing values for either measurement were excluded. Spearman’s correlation coefficient (ρ) and sample size (n) are indicated in each panel. Lines indicate linear fits and are included to visualize the direction of the associations. (D) Definition and scoring of the origin-mapped and sepsis-biomarker protein panels used to evaluate human plasma samples. Origin-mapped panels were defined from the cross-species analysis, and sepsis-biomarker panels from the indicated datasets. For each panel, protein abundances in human plasma were summarized into a per-sample score using the first principal component (PC1). This approach was used to transform protein intensities for each panel into a single score per panel and sample. PC1, first principal component. (E) Heatmap showing PC1 scores for 18 protein panels across 317 patient plasma samples. Colors indicate PC1 scores from low to high. Rows (protein panels) and columns (patient samples) were hierarchically clustered using Euclidean distance and Ward’s minimum-variance linkage (Ward.D2), with dendrogram branches reordered according to cluster mean. Patient samples were partitioned into four clusters (C1–C4) and protein panels into three clusters, indicated by gaps in the heatmap. (F) Clinical characteristics of the four patient clusters (C1–C4) identified from the protein-panel profiles in (E). Kaplan–Meier curves show 30-day survival from study inclusion; deaths within 30 days were considered events, and patients surviving beyond this period were censored at day 30. Differences between clusters were assessed using the log-rank test (P value shown). Bar plots show the numbers and percentages of patients admitted to the intensive care unit (ICU) or receiving vasopressor treatment, with the number meeting each criterion and the total number evaluated indicated for each cluster. Distributions of Sepsis-Induced Coagulopathy (SIC) score, Sequential Organ Failure Assessment (SOFA) score, and number of organ failures at admission are shown as violin and box plots, with individual patients represented as points. Missing observations were omitted from the respective analyses. Differences between clusters were assessed using post hoc Dunn’s tests. Significance levels are indicated as P ≤ 0.05 (*), P ≤ 0.01 (**), P ≤ 0.001 (***), and P ≤ 0.0001 (****). (G) Organ-specific dysfunction across the four patient clusters identified in (E). Bar plots show the numbers and percentages of patients with organ-specific SOFA scores > 0 at admission. For each organ and patient cluster, the number of patients with a score > 0 and the total number of patients with available data are indicated above the corresponding bar. Missing observations were omitted.

To determine whether tissue-derived plasma proteins capture disease severity, we assembled 17 organ- and cell-specific protein panels (**Table S7)** derived from the experimental models based on the results shown in **Figure 4E**, together with a conserved sepsis-response panel comprising 43 secreted proteins^33^ identified across the human and animal datasets. For each panel, protein abundances were summarized by the first principal component (PC1) of the panel’s log2 intensities across all patients (centered and unscaled), yielding one signature score per patient and panel (**Figure 5D**). PC1 explained a median of 43% of within-panel variance (range 20–96%; median 2.8-fold more than PC2) and was strongly correlated with mean panel abundance (median r = 0.91) (**Figure S5**).

In the next step, we used the signature scores to divide the patients into four patient clusters (C1-C4) by unsupervised hierarchical clustering. C1 was the largest group (52%; n=164) and was characterized by generally low signature scores, whereas progressively higher scores were observed across C2 and C3, with C4 (3%; n=11) displaying the most pronounced score across multiple tissue- and cell-derived signatures (**Figure 5E, Table S7**). Organ- and cell-specific signatures clustered separately from classical inflammatory biomarkers, with liver-, spleen-, and neutrophil-derived panels contributing prominently to patient stratification, whereas lymphocyte-derived signatures showed comparatively limited changes. Comparison with the baboon model showed that many of the same tissue-derived signatures increased across disease progression in both species, although the magnitude of these changes was markedly lower in the human cohort (**Figure S6**).

We next examined whether the molecularly defined patient clusters were associated with increasing disease severity. Despite being derived exclusively from plasma protein signatures, the C1–C4 clusters showed a marked gradient in clinical severity (**Figure 5F**). Patients in C4, characterized by the highest signature scores, had approximately 60% 30-day mortality, more frequent intensive care admission and vasopressor requirement, an average of three failing organs, and significantly higher sequential organ failure assessment (SOFA), HBP levels and sepsis-induced coagulopathy (SIC) scores (**Figure 5F** and **Figure S7**). In contrast, patients in C1, characterized by low tissue-derived signature scores, exhibited limited organ dysfunction, mortality below 10%, and minimal need for intensive care. Moreover, elevated tissue-specific lung, brain, kidney, and liver plasma signatures were associated with a higher proportion of patients exhibiting elevated organ-specific SOFA scores for the corresponding organ systems (**Figure 5G**). Thus, despite the substantial biological and clinical heterogeneity of human sepsis, tissue-derived plasma signatures stratified patients according to organ dysfunction and overall disease severity.

Collectively, these analyses demonstrate that tissue-resolved plasma proteomics provides a quantitative framework for assessing organ dysfunction in human sepsis. Conserved tissue-derived signatures capture core features of tissue injury across experimental models and human disease and stratify patients according to clinical severity. Together with the preceding cross-species analyses, these findings support circulating tissue-derived proteins as dynamic molecular reporters of organ status across species.

## Discussion

Blood plasma continuously exchanges proteins with tissues, creating an opportunity to monitor organ biology through minimally invasive sampling. In our previous work, we established methods to infer the tissue origin of circulating proteins and recently generated a tissue-resolved plasma proteome atlas that systematically assigned plasma proteins to their organs and cell types of origin^1^. Here, we extend the concept by demonstrating that tissue-derived plasma proteins may function as quantitative molecular reporters of organ status. Across experimental sepsis models and human patients, conserved tissue-derived plasma signatures tracked tissue injury, disease severity, and clinical outcome, positioning plasma proteomics as a promising platform for monitoring organ health across species.

Although organ dysfunction is the defining feature of sepsis, the molecular assessment of organ dysfunction remains limited. We show that sepsis induces extensive and conserved organ-specific proteome remodeling accompanied by the increase of tissue-derived proteins in the circulation. Tissue-derived plasma signatures correlated with bacterial burden, histopathological injury, disease severity, and established clinical markers of organ dysfunction, indicating that the circulating tissue-derived proteome quantitatively reflects tissue injury. The appearance of tissue-derived proteins in plasma is likely driven by multiple biological processes, including regulated protein secretion, cellular turnover, and disruption of vascular barrier integrity. While endothelial dysfunction likely contributes to protein exchange during sepsis, the quantitative relationship between tissue-derived plasma signatures and independent measures of tissue pathology indicate that the circulating proteome reflects the integrated physiological state of affected organs rather than vascular leakage alone.

Current clinical assessment of organ injury and dysfunction relies on combinations of physiological measurements and a limited number of organ-specific biomarkers, including troponins, creatinine, alanine aminotransferase, and bilirubin. In contrast, tissue-resolved plasma proteomics simultaneously measures thousands of proteins originating from multiple organs, enabling systems-level assessment of organ status from a blood sample. Rather than relying on individual biomarkers, tissue-derived plasma signatures can capture coordinated changes across tissue-specific protein networks, providing a more quantitative measure of organ dysfunction and disease progression. In this work, we assembled panels of tissue-specific proteins for each organ, based on the notion that no single protein is likely to be consistently informative across all individuals and that proteins associated with tissue damage or dysfunction may vary between individuals. Grouping proteins into panels may also reduce reliance on highly accurate quantification of any one protein. Further studies are needed to prioritize proteins within each panel and identify those most informative of organ damage. This will require robust quantitative assessment of organ dysfunction and evaluation of individual circulating tissue-specific proteins to determine whether a smaller, more informative set of proteins can improve panel performance. With further refinement and validation, these signatures have the potential to complement existing diagnostic approaches by providing a comprehensive molecular view of organ health.

Several limitations should be considered. Although tissue-derived plasma signatures were remarkably conserved across mice, baboons, and humans, our analyses were restricted to sepsis, and it remains to be determined whether similar quantitative relationships extend to other forms of acute and chronic organ injury. Moreover, the appearance of tissue-derived proteins in plasma reflects the combined effects of secretion, cellular turnover, tissue injury, proteolytic processing, and altered vascular permeability, and the relative contribution of these processes remains unclear. Likewise, assignment of proteins to their tissues of origin relies on the current tissue-resolved plasma proteome atlas and will continue to improve as more comprehensive spatial and single-cell reference maps become available. Finally, although tissue-derived plasma signatures showed associations with organ dysfunction and clinical outcome, prospective validation in larger and more diverse patient populations is required before their diagnostic and prognostic utility can be evaluated.

These limitations also highlight directions for future research. Defining the biological mechanisms governing the release, processing, and clearance of tissue-derived proteins will improve understanding of how circulating protein signatures reflect tissue physiology and pathology. Determining whether proteins circulate predominantly as intact molecules or as proteolytic fragments, and how these molecular forms influence circulating half-lives and temporal dynamics, will be important for optimizing quantitative tissue-derived plasma signatures. In addition, sepsis is characterized by heterogeneous time-dependent trajectories of organ dysfunction, and longitudinal studies relating plasma signatures to organ-specific pathology across injury and recovery will be essential for establishing their mechanistic basis and refining their clinical application.

More broadly, our findings suggest that the circulating proteome represents a dynamic molecular representation of whole-body physiology. Although demonstrated here in sepsis, the same framework is possibly applicable to a wider range of conditions characterized by organ remodeling or injury, including transplantation, cancer immunotherapy, trauma, cardiovascular disease, metabolic disorders, and aging. Integrating tissue-resolved plasma proteomics with longitudinal clinical sampling, spatial proteomics, and machine learning may ultimately enable reconstruction of organ-specific physiological states directly from blood, providing a foundation for precision monitoring of human health.

## Material-Methods

### Proteomic data sets

Proteomic data analyzed in this study were derived from eight infection cohorts spanning three host species (*Mus musculu*s, *Papio anubis*, and human). Six murine cohorts, generated using distinct bacterial pathogens and infection routes, were processed and analyzed as a single integrated data set. The other two cohorts were each analyzed separately, reflecting differences in pathogen species, sample matrix, and experimental design (**Table 1-2, Table S1**). Five cohorts were derived from previously published or submitted work; two murine cohorts are unpublished. Sample and Data Relationship Format for Proteomics (SDRF)^34^ tables for all proteomic samples are in Table S1-1.

### Mouse infection models

Proteomic data from six murine bacterial infection models were integrated and analyzed together: subcutaneous *Streptococcus pyogenes* AP1 infection^17,35^, intraperitoneal *Escherichia coli* O18:K1 infection^15^, intravenous *Staphylococcus aureus* USA300/TCH1516 infection^16^, intranasal *Klebsiella pneumoniae* infection, intranasal *Streptococcus pneumoniae* infection, and intraperitoneal *S. pyogenes* infection (methods details are below). Full method descriptions for the published cohorts are provided in the original references. Briefly, C57BL/6(J) mice were infected with the respective pathogen and sacrificed at defined time points post-infection (spanning 6–36 h across studies), with blood and organs (liver, kidney, spleen, heart, lung, and/or skin, depending on the study) collected and processed for proteomic analysis.

### Animals (IN-Spn and IN-Kpn)

C57BL/6J mice were obtained from Janvier (Le Genest, France) and housed under specific pathogen-free conditions at the Animal Research Institute of the Academic Medical Center, Amsterdam. Ethical approval for these experiments is described in the Ethics statement below.

### Experimental pneumonia and sample collection (IN-Spn and IN-Kpn)

Pneumonia was induced by intranasal administration of either *Klebsiella pneumoniae* (1 × 10⁴ CFU; ATCC 43816) or *Streptococcus pneumoniae* (5 × 10⁴ CFU; ATCC 6303), as previously described ^36,37^. Healthy, uninfected mice were included as controls. Mice were matched for age and sex, with eight animals included per experimental condition and time point. At 6, 16, or 40 hours post-infection, mice were anesthetized with ketamine and dexmedetomidine, as previously described^36^. Blood was collected by cardiac puncture into heparinized tubes and kept on ice. Blood samples were initially centrifuged at 400 × g for 10 minutes at 4 °C to separate plasma from blood cells. The plasma fraction was collected and centrifuged again at 2,000 × g for 10 minutes at 4 °C, before being transferred to Eppendorf tubes and stored at −20 °C.

The remaining blood cell pellet was resuspended in 100 µL erythrocyte lysis buffer (ELB; QIAGEN), transferred to 5 mL ELB, and incubated on ice for 10 minutes. Following centrifugation at 400 × g for 10 minutes at 4 °C, the supernatant was carefully removed. The erythrocyte lysis procedure was repeated, after which the cell pellet was resuspended in 500 µL PBS and centrifuged again at 400 × g for 10 minutes at 4 °C. The resulting pellet was resuspended in 350 µL RLT buffer (QIAGEN) and stored at −20 °C until further processing.

Following euthanasia, lungs, spleens, and livers were harvested and weighed. Organs were homogenized in sterile cold PBS (4 mL per gram of tissue), as previously described^36^. The homogenates were divided into two fractions: one for determining bacterial loads by counting colony-forming units (CFU) and the other for proteomic analysis. For proteomic analysis, 50 µL of each organ homogenate was transferred to RLT buffer and stored frozen until further processing.

### Baboon infection model

Longitudinal blood plasma samples (n = 29) from 5 *P. anubis* individuals challenged with a lethal dose of *E. coli*, were obtained from Keshari et al., 2017^19^.

### Sample preparation, mass spectrometry, and data processing (animal models)

Plasma and organ homogenate samples from the animal cohorts in Table 1 where MS-data is ‘This Study’ were denatured in 8 M urea, reduced with Tris(2-carboxyethyl)phosphine (TCEP, Sigma-Aldrich), alkylated with iodoacetamide, and digested with sequencing-grade modified trypsin (Promega), followed by C18 solid-phase clean-up (Harvard apparatus). Peptides were analyzed by data-independent acquisition (DIA) mass spectrometry on a Q-Exactive HF-X mass spectrometer (Thermo Fisher Scientific) coupled to either EASY-nLC 1200 or UltiMate 3000 RSLCnano Ultra-High-Performance Liquid Chromatography systems (both from Thermo Fisher Scientific) with the analytical column ES903 (Thermo Fisher Scientific), see Table S1-1 for details and previously published MS settings. DIA was performed using with variable MS2 isolation windows at resolution 30,000 adapted to generic tryptic peptide precursor ion density across the MS1 m/z range (350-1650 at resolution 120,000), as previously described^38^. MS raw-data was stored and managed with OpenBIS^39^. The DIA data from all six mouse cohorts (Figures 2 and 3) comprising 1210 raw files were searched per sample type using DIA-NN^40^ v1.8.1 or for the cross-species comparison in Figure 4 with DIA-NN v2.3.2. The used spectral libraries with cysteine carbamidomethylation was set as a fixed modification were predicted with DIA-NN from UniProt^41^ canonical protein fasta-files per species (*M. musculus* UP000000589 v2023_03, *P. anubis* UP000028761 v2025_03) and DIA-NN version. Searches were performed in two consecutive steps. Following the initial search, a reduced spectral library was generated with UniProt entries retained after the first search without false discovery rate (FDR) control.

### Sample preparation and mass spectrometry (clinical samples)

351 human plasma samples, see Table 1–2 and Table S1, were obtained from a prospective, cross-sectional, international multicenter cohort of adult emergency department patients with suspected sepsis^20^.

For P2 Plasma enrichment (Biognysis AG), 100 µL of EDTA plasma from each sample was incubated with P2 magnetic beads in the manufacturer’s binding buffer. The automated workflow for protein enrichment, reduction, alkylation, and digestion was performed on the KingFisher Apex platform (Thermo Scientific) according to the manufacturer’s instructions. TCEP and chloroacetamide (Sigma-Aldrich) were used for reduction and alkylation, respectively, and proteins were digested using LysC and trypsin (Promega). Following digestion, peptides were cleaned using an OASIS HLB elution plate (Waters). The samples were subsequently dried using SpeedVac and stored at −80 °C until the time for injection. Peptides were reconstituted using 1% acetonitrile and 0.1% formic acid. Peptide concentrations were determined using the Micro BCA (mBCA) protein assay (Pierce).

Biognosys P2-enriched patient plasma sample peptides were separated using the Thermo Scientific Vanquish Neo UHPLC in a trap-and-elute injection configuration and analyzed with the Thermo Scientific Orbitrap Astral Zoom Mass Spectrometer. A Thermo Fisher Scientific EASY-Spray PepMap HPLC ES906 column (150 μm × 15 cm, 2 μm particle size) was used for analytical separation. Five hundred nanograms of peptides from each plasma sample were injected in randomized order across all sample preparation batches, biological classes, and the two instrument data acquisition batches. Each data acquisition batch consisted of two 96-well plates analyzed in randomized sample order. Sample preparation quality control (QC) samples, consisting of three samples per plate, were analyzed at the beginning of each data acquisition batch. Matrix-matched pooled peptide analytical QC samples were analyzed every 30 injections to monitor longitudinal analytical performance. Patient and QC digested peptide samples were separated using a 60 samples-per-day (SPD) chromatographic method with a 23.35-minute gradient. Details of the chromatographic gradient and LC configuration are provided in Supplemental Table S1-2. Eluted peptides were analyzed using narrow-window data-independent acquisition (nDIA) on the Orbitrap Astral Zoom mass spectrometer. Full-scan MS1 and nDIA MS2 acquisition parameters are provided in Supplemental Tables S2 and S3.

#### Data Processing

All mass spectrometer output files, n = 379 including QC pools, were analyzed using Spectronaut v 20.4.260109 (Biognosys AG). A comprehensive spectral library was generated using protein FASTA files against *H. sapiens* (sp_canonical TaxID=9606; 20,435 Swiss-Prot reviewed entries, UniProt). Default search parameters were applied during the DIA analysis search. More specifically, enzyme and modification parameters were set at trypsin enzyme specificity with a maximum of two missed cleavages, carbamidomethylation of cysteines (fixed modification), and oxidation of methionine and N-acetylation of proteins (as variable modifications). Spectral matching and identification assignments were performed with a false discovery rate (FDR) of 1% at the precursor and protein group level. Quantification was based on MS2 peak areas, no imputation strategy was used, and local normalization was applied.

### Human proteome distribution atlas (HA)

Human proteome distribution atlas data was downloaded from the original publication’s Table S10 (‘mmc11.xlsx’). Proteins with a single tissue or blood-cell label in column “Global.label” were classified as tissue-specific (21 tissues, grouped into organ systems) or cell-specific (8 blood/immune cell types), those labelled “plasma prot.” as plasma-specific, and proteins with multiple labels or the “common” label as non-specific.

### Cross-species ortholog inference

Orthologous groups among human, *P. anubis*, and *M. musculus* proteomes were inferred using FastOMA^22^ v0.4.0 using the LUCA OMAmer database^42^ and the Newick species tree ‘((PAPAN,HUMAN),MOUSE);’. The human UniProt entries was from HA and animal entries as stated above.

### MS data processing

Protein quantification outputs from DIA-NN and Spectronaut with 1 % FDR was log_2_-transformed and used for downstream analyses. Missing protein quantification values was assumed to be left-censored were imputed using the QRILC^43^ (Quantile Regression Imputation of Left-Censored data) method with sigma parameter set to 0.5. 34 human samples without corresponding clinical annotations were excluded from downstream analysis, leaving 317 samples for further analysis (see Table S1). Although excluded, the 34 patient samples and 28 QC samples contributed to spectral library generation and cross-run normalization during the Spectronaut search in previous step.

Differential protein abundance from the animal models was done with moderated t-statistics from the R package limma^44,45^ v3.64.3 using intensity trend-fitting and robust empirical Bayes variance shrinkage. Repeated *M. musculus* batches were consensus correlated and for *P. anubis* the individual animal IDs were included as fixed effects in the design matrix to account for repeated measurements from the same animal. Protein abundance was modeled as function of normalized hours post-infection (nHPI) using linear regression for samples without any drug intervention. For defining the conserved *M. musculus* response in Figure 2, two contrasts were tested per protein and sample type: an average slope (avg_slope) across models and a per-model slope for proteins quantified in every infection model per sample type. The conserved - response proteins were defined as having an average time-response magnitude of |avg_slope| ≥ log₂(1.5), BH-adjusted p-values ≤ 0.01 and crossed the lenient per-model cut-off |slope| ≥ log₂(1.25) in the same direction in every infection model. Divergent response proteins were not in the conserved response and ≥ 1 model passed the per-model cut-off |slope| ≥ log₂(1.5) and per-model BH-adjusted p-value ≤ 0.01. To define differential increasing *M. musculus* plasma proteins in Figure 3, a separate limma slopes of protein abundance against nHPI was fitted independently within each infection-model batch without a global protein quantification concordance filter. Per-batch slopes were aggregated per protein into a Fisher-combined, BH-corrected p-value across batches together with the fraction of batches with a positive slope > 0.5. Proteins were mapped to tissue/cell-specific HA labels and the number of proteins per label was counted at Increase.

### UMAP of mouse samples

Sample-level proteomic structure was visualized with UMAP (Uniform Manifold Approximation and Projection) using the R package uwot v0.2.4 (umap2, spectral PCA initialization). For each sample type, the protein groups that passed filtering in the largest number of datasets were kept, and these lists were combined across biospecimens. Values for proteins not quantified in a given biospecimen were set to zero. First, an overview embedding of all runs (1,210 runs × 9,322 protein groups) was computed from log2 intensities, with 250 nearest neighbors and a minimum distance of 0.4. Each biospecimen was labelled at the median of its sample coordinates. Second, to show the infection response, log2 intensities were converted to z-scores against the uninfected controls (0 h post-infection) within each dataset. The analysis was restricted to infected animals without intervention and to proteins quantified in at least four biospecimens (846 runs × 4,290 protein groups). This embedding was computed with 15 nearest neighbors and a minimum distance of 0.2. Samples were colored by biospecimen, and point transparency was scaled by normalized time post-infection: hours post-infection divided by the experimental endpoint of each dataset. The same embedding was also shown faceted by sample type, with free axis scales.

### Weighted Gene Co-expression Network Analysis (WGCNA)

Protein co-expression networks were built with the WGCNA^28^ R package v1.74 on the mouse dataset. Analysis was restricted to proteins quantified in ≥7 sample types yielding a 906 sample × 1822 protein matrix after function ‘goodSamplesGenes’ quality filtering. The network was constructed with blockwiseModules function using ‘Signed Hybrid’ network type and Soft-threshold power at 16 producing 5 modules (759/286/201/100/72 proteins). Module eigengenes were averaged per tissue for visualization.

### Dose-response curves

Non-linear regression analysis with four-parameter logistic curves was generated with the R package ‘drc’ v3.0.1 using the function ‘L4’ with default parameters. Data points were presented as the mean with 95% bootstrap confidence intervals as lines.

### Metascape analysis

Functional enrichment analysis of proteins was performed with Metascape^46^ v3.5.2026-02-01 using the ‘Multiple Gene Lists’ option with default parameters on https://metascape.org/ using UniProt Entry as identifiers. For *P. anubis* proteins FastOMA inferred human UniProt orthologous entries was used. Terms and hypergeometric p-values was extracted from ‘_FINAL_GO.csv’ and ‘metascape_result.xlsx’ result tables.

### Mouse proteome data

Protein quantification data from the Mass spectrometry-based draft of the mouse proteome^32^ was from the original publication’s Supplementary Table 1 and filtered for the ‘Sample Name’ terms ‘frontal lobe’, ‘liver’, ‘lung’, ‘pancreas’, ‘skeletal muscle’ and ‘spleen’ with quantification values from ‘IBAQ (Log10)’ columns. The terms were mapped to HA ‘Global.label’ terms ‘brain’, ‘liver’, ‘lung’, ‘pancreas’, ‘muscle’ and ‘spleen’.

### Cross-species protein panels

Cross-species plasma protein panels were derived from two starting protein sets. The origin-mapped labels from HA and a sepsis panel based on secreted sepsis biomarkers curated in the Open Targets Platform^33^ (release v25.12; accession HP:0100806). FastOMA was used to infer orthologs of these proteins in *P. anubis* and *M. musculus*, and orthologs showing increased abundance in *E. coli*-induced sepsis in *P. anubis* alone or in both host species were retained. The resulting 18 protein panels with 426 proteins were then applied to the human plasma proteomic data. Principal component analysis (PCA) was performed on centered protein abundance data per sample, and the first principal component (PC1) score was used as a panel summary score. PC1 was oriented to correlate positively with mean protein abundance across samples. PC1 scores for each panel and patient sample were hierarchically clustered (Ward’s method, D2) into four patient clusters without differential abundance testing for human proteins.

### Patient cluster analysis

Patient survival was analyzed with the survival and ggsurvfit R packages. Time-to-event was defined from study inclusion, and death was scored as an event until the 30-day follow-up window. Survival curves were estimated by the Kaplan–Meier method, stratified by heatmap-derived cluster, and compared with the built-in log-rank test. Global differences of clinical variables between cluster were assessed using Kruskal–Wallis test (Monte Carlo p-value), with post hoc Dunn tests (Benjamini–Hochberg adjusted).

### Data visualization

Plots were generated using the R packages ggplot2 v4.0.0, ComplexHeatmap v2.24.1, and circlize v 0.4.16,

### Ethics statements

#### Mouse studies

The mouse cohorts comprised two unpublished performed animal studies (IN-Spn and IN-Kpn) and four cohorts derived from previously performed animal experiments (SC-Spy, IP-Eco, IV-Sau, and IP-Spy). All animal experiments were conducted with prior approval from the relevant institutional or regional animal ethics authorities and in accordance with applicable institutional and national guidelines for the care and use of laboratory animals. The IP-Eco, Sc-Spy and IP-Spy studies were approved by the Malmö/Lund Institutional Animal Care and Use Committee under ethical permit 03681-2019. IP-Eco used nine-week-old female and male C57BL/6J mice, whereas IP-Spy and Sc-Spy used nine-week-old female C57BL/6J mice. The IV-Sau study used 8–10-week-old C57BL/6 mice and was approved by the University of California San Diego Institutional Animal Care and Use Committee under protocols S99127 and S00227M. The IN-Spn and IN-Kpn studies were approved by the Central Authority for Scientific Procedures on Animals and the Institutional Animal Care and Use Committee of the University of Amsterdam under protocol DIX17-4125-1-14 and used C57BL/6J mice.

#### Baboon study

The original baboon experiments were conducted in compliance with the Animal Welfare Act, the *Guide for the Care and Use of Laboratory Animals*, and the NIH Office of Laboratory Animal Welfare requirements. The study protocol received prior approval from the Institutional Animal Care and Use Committees of the Oklahoma Medical Research Foundation and the University of Oklahoma Health Sciences Center. The animals were 3–4 years old and included both males and females, as previously described^19^. No additional experiments involving live non-human primates were performed for the present study.

#### Clinical study

Human plasma samples were obtained from the prospective, international multicenter cohort of adult emergency department patients with suspected infection/sepsis described previously^10,20^, NCT02366650. The study was approved by ethics committees at participating centers: Lund 2014/41, Bern KEK 315/14 and Vancouver H11-00505. The present proteomic analyses were performed using de-identified samples and associated clinical data.

## Acknowledgments

This work was supported by the Swedish Research Council (Vetenskapsrådet, VR) (2023-02107 and 2024-06149), Vinnova (2023-04243) and Alfred Österlunds Foundation E.M. was funded by the Wenner-Gren Foundation (FT2020-0003), Birgit and Hellmuth Hertz Foundation, The Hedda and John Forssman Foundation. J.D.E. is supported by National Institutes of Health (NIH) grants HL131474 and AI185519. F.L. is supported by the National Institute of General Medical Sciences, NIH grant GM141040. Support from the Swedish National Infrastructure for Biological Mass Spectrometry (BioMS), funded by the Swedish Research Council, is gratefully acknowledged. The computations were partly enabled by resources provided by LUNARC, The Centre for Scientific and Technical Computing at Lund University.

## Notes

### Competing Interest Statement

The authors have declared no competing interest.

